# A biomechanical model of the human appendix during acute appendicitis

**DOI:** 10.64898/2026.12.02.770893

**Authors:** Redowan A. Niloy, Maria A. Holland

**Author notes:** Corresponding author, (M.A. Holland).

## Abstract

Acute appendicitis is one of the most common gastrointestinal emergencies, yet the biomechanical mechanisms governing appendiceal wall deformation and perforation remain poorly understood. As recent understanding has demonstrated the immunological role of the appendix and clinicians increasingly try to preserve the organ, it is crucial to understand the risk of perforation and rupture. We develop a model of the appendix as a five-layered cylindrical structure comprising the mucosa, submucosa, inner muscularis, outer muscularis, and serosa, with layer-specific constitutive behavior represented using neo-Hookean and Gasser–Ogden–Holzapfel hyperelastic formulations. Geometric parameters and layer thickness ratios are obtained from histological image analysis and literature-based anatomical measurements. We explore how pathophysiological processes, including inflammation-driven material degradation and intraluminal pressure increase, influence appendiceal deformation and stress. The framework models acute appendicitis progression as well as lymphoid hyperplasia (a distinct pathology) using finite-growth theory. Finite-element simulations demonstrate that stress localizes predominantly within the submucosa and inner muscularis layers and increases nonlinearly with intraluminal pressure. Under identical loading conditions, the inner muscularis experiences markedly elevated stress when inflamed compared to healthy properties, suggesting increased rupture susceptibility. Importantly, substantial changes in layer stress can occur although the outer diameter does not noticeably change suggesting that radiological markers might be an incomplete indicator of rupture risk. To the best of our knowledge, this study presents the first multilayered computational biomechanical model of the human appendix. The proposed framework is a preliminary step toward a mechanistic understanding of appendicitis progression as a coupled problem of inflammation, growth, and pressure-driven mechanical vulnerability.

**Highlights:**

- First multilayered finite-element model of the human appendix wall
- Stress concentrates in the submucosa and inner muscularis under pressure
- Inner muscularis stress rises as inflamed tissue softens
- Layer stress can change while the outer diameter barely changes
- Lymphoid hyperplasia growth drives the same wall-stress pattern

## 1. Introduction

The human gastrointestinal tract is a continuous pathway extending from the mouth to the anus (Fig. 1A). The human vermiform (worm-shaped) appendix is a cylindrical, tube-like structure with a rounded distal end, extending from the cecum of the large intestine (Standring and Gray, 2021). Although the appendix is one of the smallest organs in the gastrointestinal tract, it is among the most frequently subjected to clinical intervention, particularly surgical removal (Addiss et al., 1990), due to its susceptibility to inflammatory conditions (Echevarria et al., 2023).

**Figure 1.**
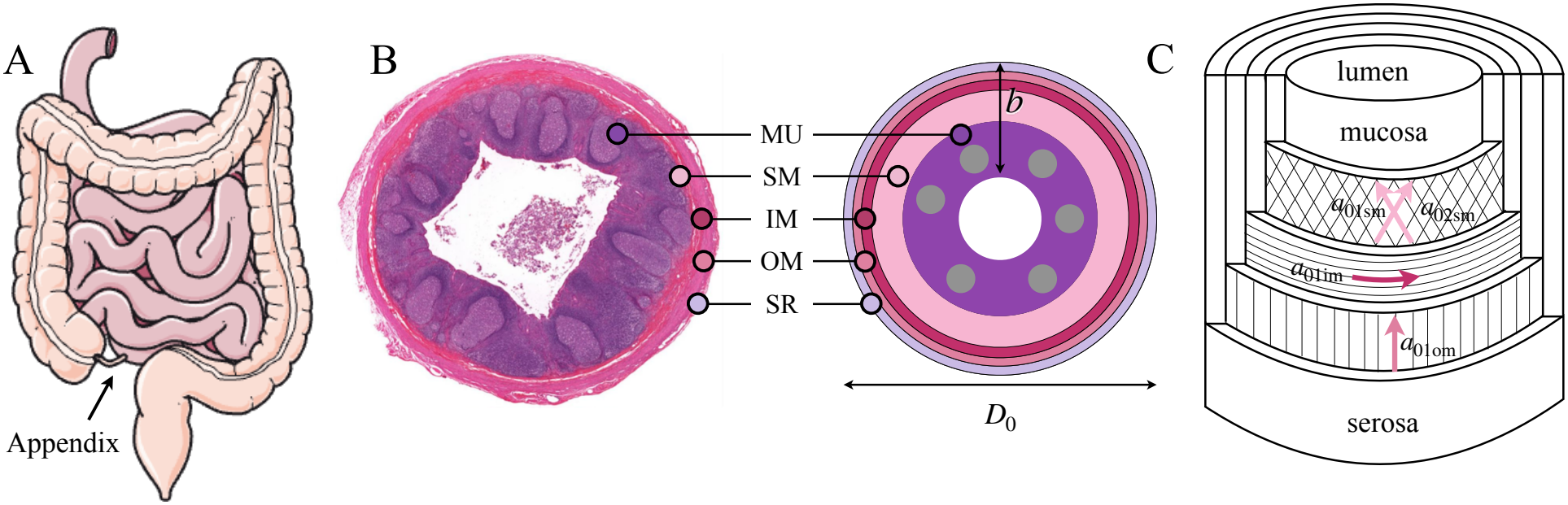
Anatomical and histological architecture of the appendix, showing its physical location and constituent tissue layers. The physical location of the appendix in the human gastrointestinal tract (adapted from Servier Medical Art (2026)). The histological features of the cross-section of the appendix with its constituting layers: mucosa (MU), submucosa (SM), inner muscularis (IM), outer muscularis (OM), and serosa (SR) (adapted with permission from the Histology guide by Sorenson and Brelje (2026)) and the geometry of our simplified model, illustrating the outer diameter (*D*_*o*_) and wall thickness (*b*). C) Preferential fiber orientation in constituent layers with unit vectors (blue) denoting fiber direction.

Histologically, cross-sectional specimens reveal five distinct layers surrounding the lumen (Fig. 1B). The mucosa (MU), the thickest and innermost layer, is composed of epithelial tissue enriched with immune cells and lymphoid follicles (Constantin et al., 2023). The submucosa (SM) is a collagen-rich connective-tissue layer that serves as one of the primary structural components of the appendiceal wall (Egorov et al., 2002), as its dense extracellular matrix provides resistance to tensile deformation. The two muscularis layers, together called the muscularis propria or muscularis externa, consist of highly aligned smooth muscle fibers that contribute to wall tension and structural integrity. The inner muscularis (IM) has circumferential alignment while the outer muscularis (OM) is aligned longitudinally (Sorenson and Brelje, 2026) (Fig. 1C). The serosa (SR) is the outermost connective-tissue layer and serves as the external boundary of the appendiceal wall (Constantin et al., 2023; Mazzucchelli and Maurer, 2004).

The appendix is significantly more prone to inflammation than other gastrointestinal organs, resulting in the pathological condition known as appendicitis, which can be acute and chronic (Salö et al., 2025). Acute appendicitis is a quick-onset inflammatory condition that can lead to severe abdominal pain, infection, and the risk of perforation if untreated (Di Saverio et al., 2020). Chronic appendicitis, on the other hand, is characterized by prolonged or recurrent low-grade inflammation and presents with intermittent abdominal discomfort instead of sudden severe symptoms (Yale et al., 2025). As acute appendicitis is the most common and severe type of appendicitis, we restrict our focus in this study to acute appendicitis.

Based on the extent and severity of infection and tissue involvement, acute appendicitis can be further classified into two major forms: uncomplicated and complicated appendicitis (Gorter et al., 2016). Uncomplicated appendicitis, also referred to as purulent, suppurative, or phlegmonous appendicitis, refers to the earlier stage of localized inflammation confined to the appendix with the wall still intact (Carr, 2000; Salö et al., 2025). Complicated appendicitis involves most of the appendiceal wall and can be divided further into gangrenous appendicitis (severe inflammation leading to tissue ischemia and necrosis in the wall) and perforated appendicitis (full-thickness rupture of the appendix, allowing leakage of intestinal contents into the peritoneal cavity) (Di Saverio et al., 2020).

The conventional explanation of acute appendicitis has been centered around primary luminal obstruction, commonly attributed to a fecolith or lymphoid hyperplasia. However, luminal obstruction is not consistently observed in patients with appendicitis and is therefore unlikely to represent the dominant mechanism in all cases (Carr, 2000).

In the contemporary interpretation, acute appendicitis is triggered by viral infection followed by bacterial involvement (Carr, 2000; Sisson et al., 1971). This infection initiates a pathological sequence that starts with bacterial proliferation, inflammation, and tissue swelling (Fig. 2). The resulting wall swelling and luminal obstruction increase intraluminal pressure, leading to vascular compression and restricted blood supply (ischemia). This progressive tissue injury can weaken the appendiceal wall through the degradation of collagen and elastin, ultimately resulting in cellular necrosis, perforation, and, in severe cases, appendiceal rupture (Fig. 2).

**Figure 2.**
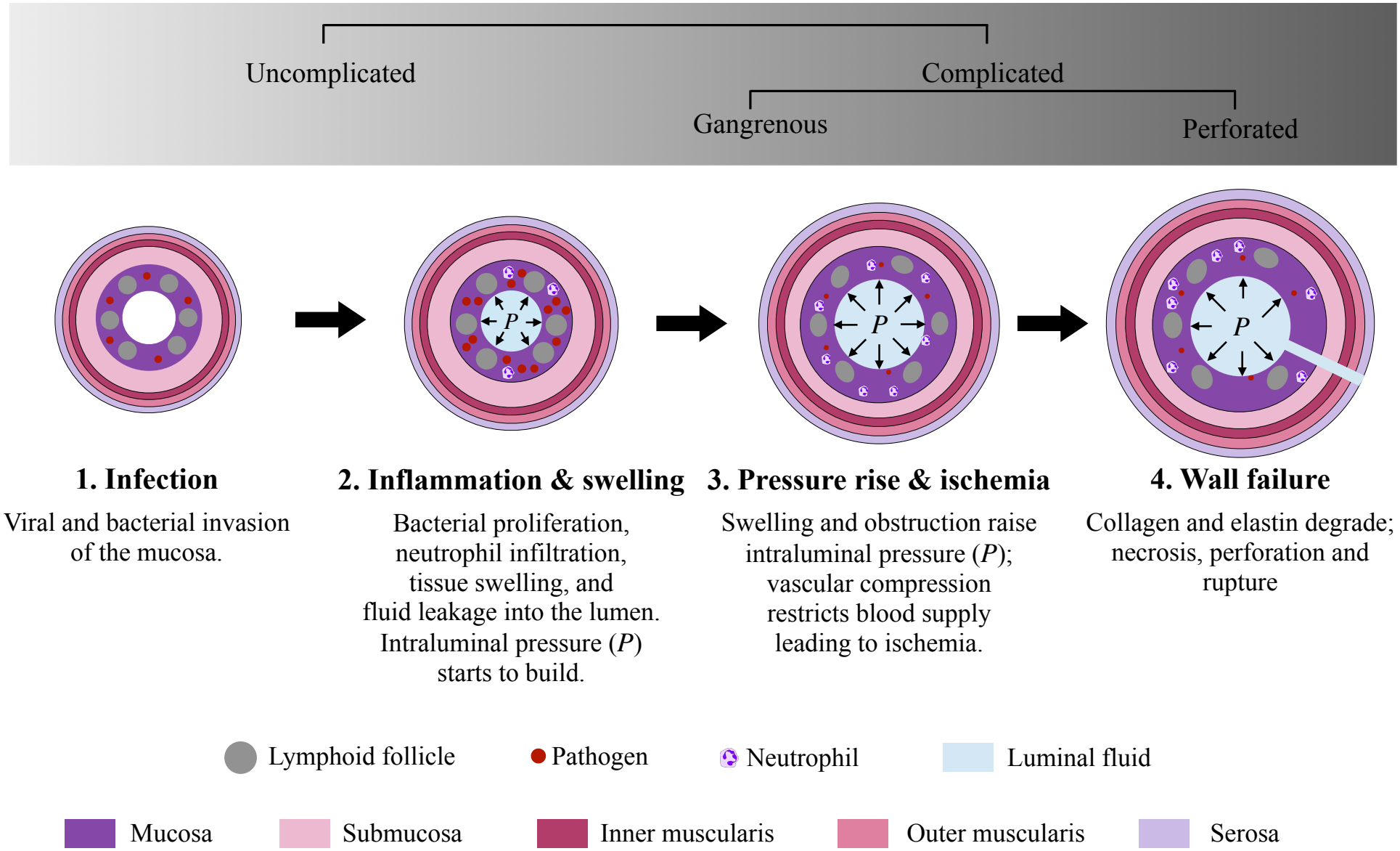
Contemporary infection-driven pathogenesis of acute appendicitis as a cascade of events, mapped onto its clinical classification. Cross-sections of the appendiceal wall show the progression through four stages: (1) viral and bacterial infection of the mucosa; (2) inflammation and swelling, with bacterial proliferation, neutrophil infiltration and fluid leakage into the lumen, as intraluminal pressure (*P* ) begins to build; (3) a further rise in *P*, with vascular compression causing ischemia; and (4) wall failure through collagen and elastin degradation, necrosis, perforation, and rupture. The top bar marks the clinical classes: uncomplicated (purulent, suppurative, or phlegmonous) and complicated (gangrenous or perforated) appendicitis.

While the human appendix was long dismissed as a vestigial organ, and removed at the earliest sign of problems (or even prophylactically), it is now recognized as serving important functions in the gastrointestinal system (Kooij et al., 2016; Yap et al., 2024; Sarkar, 2015). Its lymphoid-rich structure allows it to act as a reservoir for commensal and mutualistic bacteria that repopulate the colon after infection or antibiotic use (Randal Bollinger et al., 2007). Furthermore, it supports mucosal immunity through B-cell responses and early immune training, such that appendectomy increases disease risk (Bemark et al., 2024; Bando and Colonna, 2016). This recent understanding of the functions of the appendix has affected clinical decision-making; surgeons now increasingly attempt to preserve the appendix, when clinically appropriate, to avoid potential long-term issues in immune or microbial balance.

Despite advances in understanding the biological progression of appendicitis, the mechanical effects of inflammation-driven swelling, growing intraluminal pressure, and progressive degradation of the appendiceal wall remain poorly quantified. Key unexplored questions include how inflammation changes layer-specific mechanical behavior, how pressure and stress distributions evolve during disease progression, and what mechanical conditions precipitate wall failure and perforation. From a biomechanical perspective, the appendix represents a small, multilayered soft tissue system whose structural integrity depends on the dynamic interaction between material properties, internal pressure, and inflammation levels. In this work, we develop a preliminary model of the appendix, including estimates of intraluminal pressure and layer-specific mechanical properties, both of which change throughout the course of appendicitis. In addition to evaluating the sensitivity to certain parameters, we simulate both typical infection-driven appendicitis and lymphoid hyperplasia, and identify potential perforation sites from the stress distributions across the wall layers.

## 2. Materials and methods

### 2.1. Constitutive model

Soft gastrointestinal tissues mechanically exhibit nonlinear behavior: compliant at low strains, then progressively stiffening as fibers straighten and bear load, typically captured with hyperelastic constitutive models. In this manuscript we consider two scenarios: (i) infection-initiated acute appendicitis, where material properties evolve with inflammation, and (ii) lymphoid follicle growth-associated inflammation, where inflammation manifests as volume growth in the mucosa. Here we first describe the hyperelastic constitutive model, relevant to both scenarios, and then introduce the finite-growth framework, used in the case of lymphoid hyperplasia. Details can be found in Appendix A.

#### 2.1.1. Hyperelastic model

Let *ℬ*_0_ denote the reference configuration of a body, with arbitrary material points ***X*** ∈ *ℬ*_0_. The body undergoes a motion ***x*** = ***φ***(***X***, *t*) to the current deformed configuration *ℬ*_*t*_, with deformation gradient

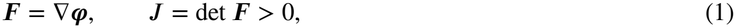

where ∇ denotes the gradient with respect to the material point ***X*** in the reference configuration. The multiplicative volumetric–isochoric split 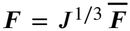 defines the modified (deviatoric) deformation gradient 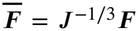, with det 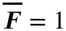. The corresponding modified right and left Cauchy–Green tensors are 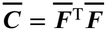 and 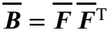, with first modified invariant 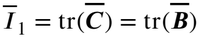.

The appendix contains both isotropic and anisotropic layers. Here we use a Gasser–Ogden–Holzapfel (GOH) model (Gasser et al., 2006) to represent both types,

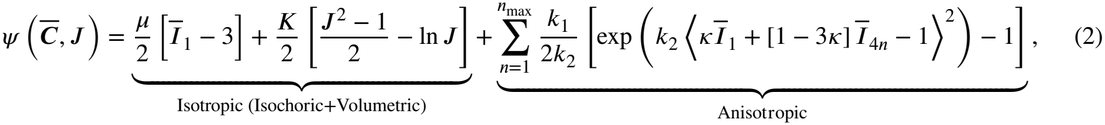

where 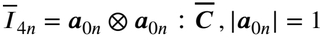 is the fourth invariant, representing the square of stretch in the fiber direction ***a***_0*n*_ and Macaulay bracket is defined as: 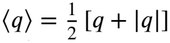.

The GOH model captures the anisotropic response to material deformation associated with the orientation of *n*_max_ fiber families, via material parameters *k*_1_, a stress-like parameter controlling how strongly fibers resist deformation, and *k*_2_, a dimensionless parameter that controls nonlinear stiffening of the fibers. The fiber term contributes only when a fiber family is stretched; fibers under compression carry no load. Importantly, setting *n*_max_ = 0 or *k*_1_ = 0 recovers the isotropic (neo-Hookean) constitutive behavior.

The second Piola–Kirchhoff stress tensor and the Lagrangian elasticity tensor can be found from the strain energy as

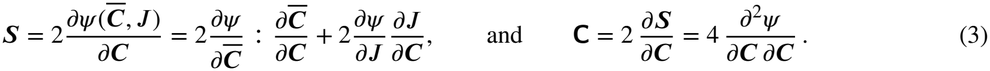

Both quantities are then pushed forward to obtain the Cauchy stress and Eulerian tangent, as required by Abaqus (Holland, 2018). The Cauchy stress expression is

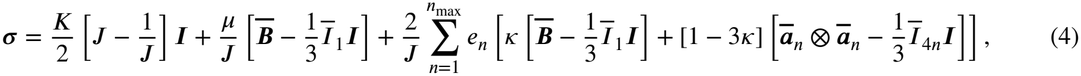

with 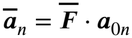 and

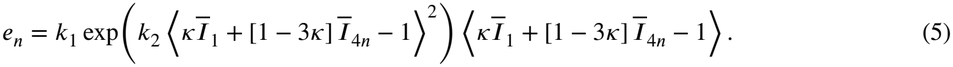

The corresponding Eulerian elasticity tensor is

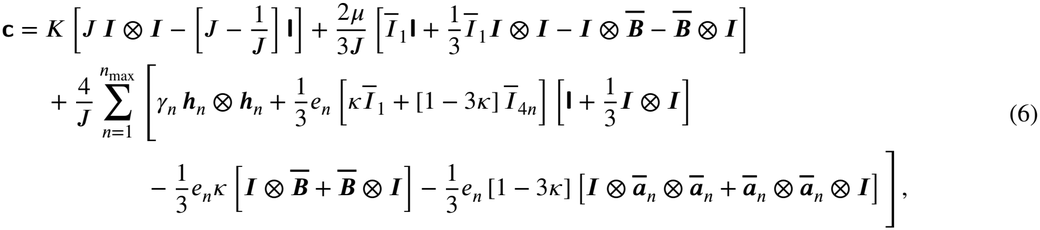

where **I** is the fourth-order symmetric identity, and

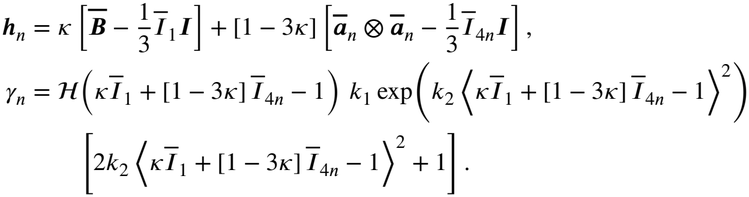

Here *ℋ*(*q*) is the Heaviside function, with *ℋ*(*q*) = 1 for *q* ≥ 0 and *ℋ*(*q*) = 0 otherwise. Together, they enforce that the fiber families resist tension only: when the fiber strain *κĪ*_1_ + [1 − 3*κ*] *Ī*_4*n*_ − 1 is negative, *e*_*n*_ = 0 and *γ*_*n*_ = 0, so a compressed fiber family contributes neither stress (Eq. 4) nor stiffness (Eq. 6). Here we assume zero dispersion, i.e., *κ* = 0 (Tang and Kang, 2024; Maier et al., 2021). The isochoric part of the isotropic term and the anisotropic term of the Cauchy stress and Eulerian elasticity tensor are derived elsewhere (Holland, 2018; Tang and Kang, 2024); the derivation of the volumetric terms is given in Appendix A.

#### 2.1.2. Growth model

To model hyperplasia, we adopt the framework of finite growth (Rodriguez et al., 1994), and multiplicatively decompose the deformation gradient,

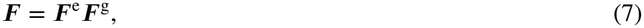

into ***F*** ^e^, the elastic (reversible) deformation, and ***F*** ^g^, the growth (irreversible) deformation. Correspondingly, the volumetric change can be decomposed as *J* = *J* ^e^*J* ^g^.

Here we assume isotropic morphogenetic growth in the mucosal layer,

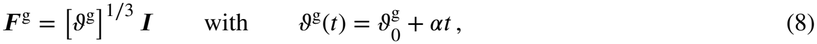

where the growth multiplier *ϑ*^g^ = *J* ^g^ represents the volume change due to growth; it is a function of time, increasing from 1 at a constant rate of *α*.

The strain energy function for the mucosa region in the lymphoid hyperplasia (LH) case is

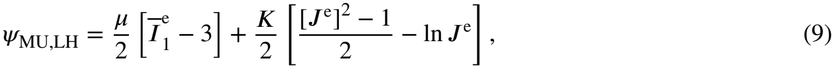

where 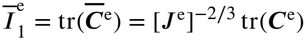. The second Piola–Kirchhoff stress tensor and elasticity tensor in the reference configuration are then found from the strain energy as

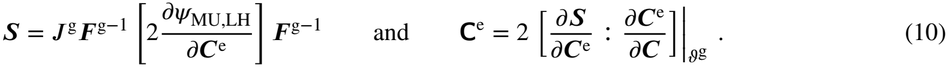

### 2.2. Anatomical dimensions

Dimensions of the appendix in the literature vary significantly, depending on different factors such as live versus cadaveric tissue, gender, age (especially in pediatric populations), and location along the colon (Sahin et al., 2026; Willekens et al., 2014; Koonthong and Phewplung, 2026). For this study, we approximate the total appendiceal dimensions from a cohort of 186 patients who underwent abdominal computed tomography imaging without clinical suspicion of acute appendicitis (Willekens et al., 2014), which found an outer diameter of *D*_*o*_ = (8.19 ± 1.60) mm and total wall thickness of *b* = (2.22 ± 0.56) mm. From those measurements, we calculate the inner and outer radii, which define the initial cross-sectional configuration of the appendiceal wall.

To determine the dimensions of the individual layers, we developed a semi-automated ImageJ-based approach that works on histological image of the appendix cross-section, obtained from public resources (Sorenson and Brelje, 2026; Dee and Leaven, 2026). Briefly, it identifies the approximate center of the cross-section, defines *N* = 12 equally spaced radial lines, and prompts a user to manually select layer boundaries along the radial lines (Fig. 3). From that, it calculates the thickness ratio of each layer, the percentage of the entire wall thickness taken up by each layer, at each radial position, and reports the mean and standard deviation. Note that the muscularis propria was segmented as a single layer (Fig. 3), and its thickness was divided equally between the inner and outer muscularis. Although the appendix is approximately circular, variations in diameter and individual layer thicknesses are observed both around the circumference of a single specimen and in different specimens along the length. However, we note that the mean ratio converges as the number of radial measurement positions increases, and that lines that cross the wall at an angle will inflate both the layer and total thickness proportionally, preserving their ratio. Three available specimens were measured; the individual results are reported in Table B.1, with the total results shown in Table 2.

**Figure 3.**
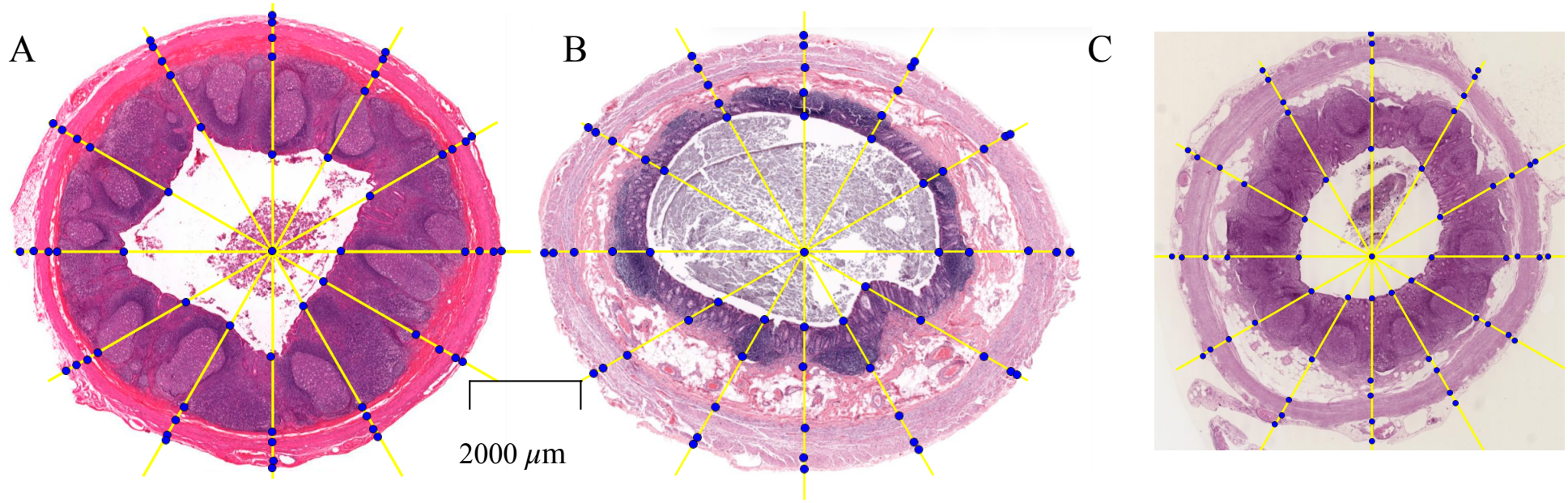
Image analysis to extract layer thicknesses from human appendiceal specimens. The yellow lines indicate the locations where thickness measurements were taken, while the blue dots mark the boundaries between the layers. (All histological images are adapted with permission. Panels A and B are adapted from the Histology guide by Sorenson and Brelje (2026). Panel C is adapted from a histology image by Nathan O’Connor, available through the University of Iowa virtual slidebox (Dee and Leaven, 2026)).

### 2.3. Mechanical properties of the appendix

Experimental measurements of the mechanical properties of appendiceal tissue are limited, and layer-specific measurements even more so. Furthermore, while the appendix is physiologically loaded in biaxial tension, some previously reported data uses indentation-based techniques, which yield a local measurement that underestimates the macroscale Young’s modulus measured in a tensile test by several orders of magnitude (McKee et al., 2011).

In order to estimate tensile properties of healthy and diseased appendix, we make three central assumptions: First, we assume that the appendix has the same mechanical properties as the colon, based on its anatomical proximity and histological resemblance to the appendix (Kostouros et al., 2020). Secondly, we assume that the relationship between indentation- and tension-based properties is constant between healthy and diseased cases. Thirdly, to estimate layer-specific properties, we assume that each layer’s stiffness is proportional to its collagen content.

#### 2.3.1. Scaling and estimation of bulk mechanical properties

We take the tensile modulus of healthy appendix to be that of the human colon, *E*_H,T_ = 630 kPa (Massalou et al., 2019). This value was measured in uniaxial stretch at the lowest tested loading rate (1 cm s^−1^), which is closest to the deformation rate expected in appendicitis. For indentation, we use data from a patient undergoing surgery for ovarian inflammation, *E*_H,I_ = 0.496 kPa (Deptuła et al., 2024). From these data, we calculate the tensile-to-indentation scaling factor *f* as

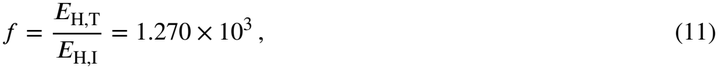

where the subscript H denotes healthy properties and I and T indicate indentation- and tensile-type studies, respectively.

To estimate purulent and gangrenous properties, we convert indentation-based data from the same study (Deptuła et al., 2024) using the tensile-to-indentation ratio,

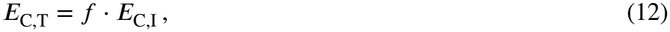

where *C* ∈ {H, P, G} denotes the condition of the tissue (healthy, purulent, or gangrenous, respectively). Hereafter, the subscript T is omitted for brevity, as all material properties considered in the remainder of this article correspond to appendix tissue under tensile loading (Table 1).

**Table 1.** Young’s modulus (mean ± standard deviation (SD)) value of appendiceal tissue in different mechanical testing conditions. Indentation-based properties are from Deptuła et al. (2024) and the tensile-based healthy property is from Massalou et al. (2019). ^*^ indicates calculated values.

|  | Healthy | Purulent | Gangrenous |
|---|---|---|---|
| Indentation (kPa) | 0.496 ± 0.026 | 0.206 ± 0.232 | 0.114 ± 0.151 |
| Tensile (kPa) | 630 ± 1250 | <sup>*</sup>262 ± 294 | <sup>*</sup>145 ± 192 |

**Table 2.**
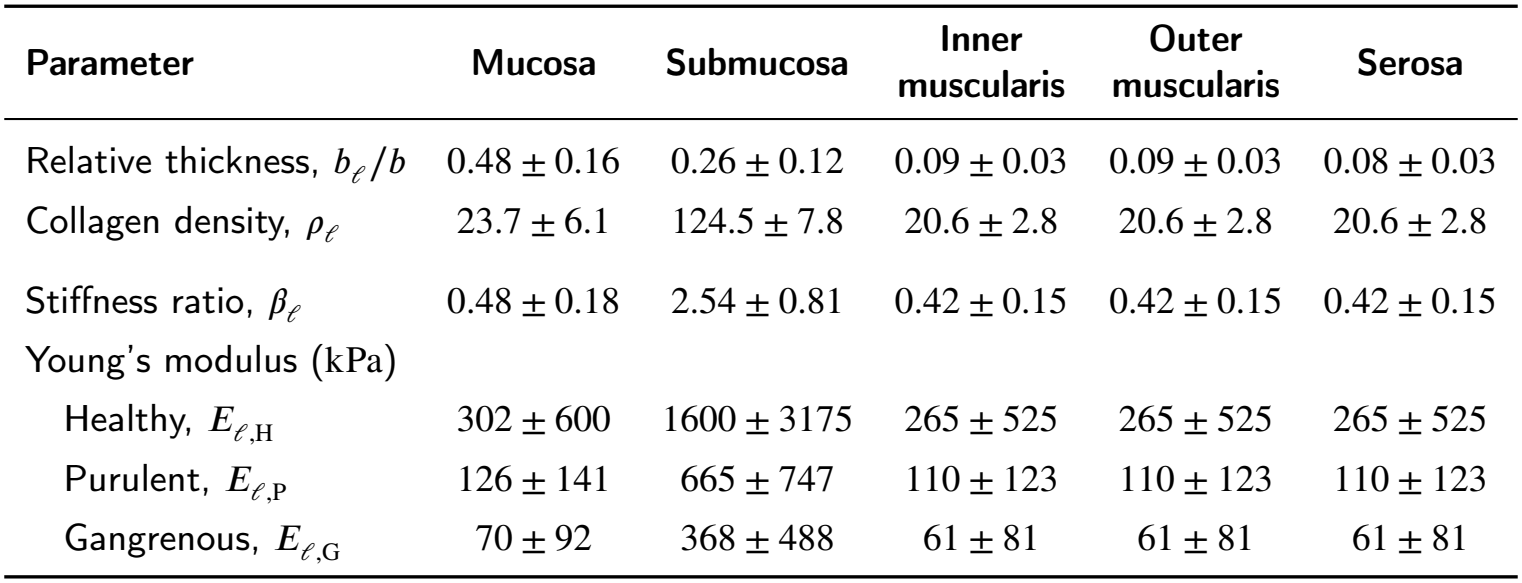
Geometrical, histological, and calculated material properties of individual appendiceal tissue layers for healthy, purulent, and gangrenous conditions. Values are reported as mean ± standard deviation (SD). The SD of the stiffness ratios, *β*_*ℓ*_, are obtained by propagation of uncertainty from the SDs of the quantities used to compute it.

| **Parameter** | **Mucosa** | **Submucosa** | **Inner muscularis** | **Outer muscularis** | **Serosa** |
|---|---|---|---|---|---|
| Relative thickness, *b*<sub>ℓ</sub>/*b* | 0.48 ± 0.16 | 0.26 ± 0.12 | 0.09 ± 0.03 | 0.09 ± 0.03 | 0.08 ± 0.03 |
| Collagen density, *ρ*<sub>ℓ</sub> | 23.7 ± 6.1 | 124.5 ± 7.8 | 20.6 ± 2.8 | 20.6 ± 2.8 | 20.6 ± 2.8 |
| Stiffness ratio, *β*<sub>ℓ</sub> | 0.48 ± 0.18 | 2.54 ± 0.81 | 0.42 ± 0.15 | 0.42 ± 0.15 | 0.42 ± 0.15 |
| Young's modulus (kPa) |  |  |  |  |  |
| Healthy, *E*<sub>ℓ,H</sub> | 302 ± 600 | 1600 ± 3175 | 265 ± 525 | 265 ± 525 | 265 ± 525 |
| Purulent, *E*<sub>ℓ,P</sub> | 126 ± 141 | 665 ± 747 | 110 ± 123 | 110 ± 123 | 110 ± 123 |
| Gangrenous, *E*<sub>ℓ,G</sub> | 70 ± 92 | 368 ± 488 | 61 ± 81 | 61 ± 81 | 61 ± 81 |

#### 2.3.2. Mechanical properties for individual layers

To date, there are no direct studies reporting the mechanical properties of the individual layers of the appendix. One contributing factor is the extremely small thickness of these layers, on the order of tenths of a millimeter, making experimental isolation and testing challenging. To address this, we assume that the stiffness of each layer is proportional to its collagen content. Collagen is a prevalent structural protein within the extracellular matrix of gastrointestinal tissues, including the appendiceal wall, that contributes substantially to tissue stiffness, tensile strength, and structural integrity under deformation (Stewart et al., 2018; Storkholm et al., 1998; Fratzl, 2008).

The collagen content in the mucosa, submucosa, and muscularis externa of the human ascending colon have been estimated from histological sections stained with Masson’s trichrome using ImageJ-based pixel analysis (Baidoo et al., 2022, 2023). Because the muscularis externa was considered as a whole, we assume equal collagen density in the inner and outer muscularis. Because collagen content in the serosa was not reported, we assume it is equal to the lowest measured density, consistent with qualitative histological descriptions of the serosa as a comparatively loose connective-tissue layer rather than a densely collagenous one (Baidoo et al., 2022). The reported or estimated mean intensities are then used as *ρ*_*ℓ*_, the collagen density in layer *ℓ* ∈ MU, SM, IM, OM, SR.

The Young’s modulus of each layer is then calculated based on how its collagen density compares to the tissue-average collagen density. The average collagen density along a radial strip of constant width can be found as

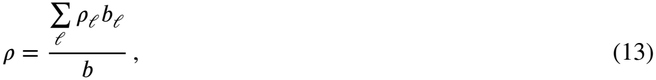

where *b*_*ℓ*_ and *b* are the layer and total thicknesses, respectively. We then assume that the stiffness ratio, between each layer’s stiffness and the tissue’s total stiffness, is equal to the ratio between each layer’s collagen density and the tissue’s overall collagen density. This ratio is calculated from the local and tissue-average collagen density as

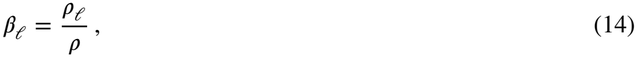

such that the Young’s modulus can be found as *E*_*ℓ*,C_ = *β*_*ℓ*_ · *E*_C_ (Table 2). For simplicity, the stiffness ratios *β*_*ℓ*_ for the material properties distribution are kept the same for healthy and diseased tissue. Since appendiceal tissue can be considered nearly incompressible, we adopt Poisson’s ratio *ν* = 0.4983, resulting in *µ*_*ℓ*,C_ ≈ *E*_*ℓ*,C_/3 and *K*_*ℓ*,C_ ≈ 100 *E*_*ℓ*,C_.

Finally, the anisotropic layers require *k*_1*ℓ*_ and *k*_2*ℓ*_; these model parameters are phenomenological, functioning as fitting parameters that could be calibrated directly if experimental data were available. We choose *k*_1*ℓ*_ = *µ*_*ℓ*_ to maintain a moderately stiffer anisotropic direction and *k*_2*ℓ*_ = 100.0 to generate a pronounced nonlinear stiffening effect. Note that this implies that changes in the tissue stiffness are also reflected in the fiber stiffness. The effects of these parameters will be discussed later.

#### 2.3.3. Collagen fiber orientation

In addition to stiffness, the orientation of collagen fibers plays a critical role in determining tissue mechanics; preferential alignment of collagen fibers imposes greater mechanical resistance in certain directions, thereby giving rise to anisotropic mechanical behavior, while random distributions of collagen produce isotropic responses. Given the lack of detailed studies on the layers of the appendix, here we adopt fiber orientations from a study on the murine large intestine (Maier et al., 2021). The reported data show dispersed fibers in the mucosa and serosa, and strongly aligned fibers in the muscular layers, and two dominant collagen fiber families in the submucosa, oriented approximately ±30^°^ relative to the longitudinal direction (Fig. 1C). Thus we assume *n*_max_ = 2 for the submucosa, *n*_max_ = 1 for the inner and outer muscularis, and *n*_max_ = 0 for the mucosa and serosa (which recovers isotropic properties).

### 2.4. Axisymmetric model of the appendix

We assume that the appendix is a cylindrical tube-like structure with constant dimensions around its circumference and along its length. Given this, we simplify further to an axisymmetric strip of wall tissue with its radial dimension equal to the total wall thickness (*b*); the longitudinal dimension is denoted *h* (Fig. 4A,B). The bottom surface is fixed longitudinally while remaining free to move radially (roller boundary condition: displacement field *u*_*z*_ = 0, *u*_*r*_ is free) (Fig. 4C). On the top surface, we employ a “plane remains plane”-type kinematic boundary condition (Dassault Systèmes, 2024b). The inner mucosal surface is subjected to distributed boundary condition equal to an intraluminal pressure of *P*_obs_ = 126 cmH_2_O = 12.356 kPa (Wangensteen and Dennis, 1939). All simulations use the hyperelastic constitutive equations described before in Sec. 2.1.1 except for the lymphoid hyperplasia case, which assumes that the mucosa layer grows due to the presence of lymphoid follicles (Kooij et al., 2016).

**Figure 4.**
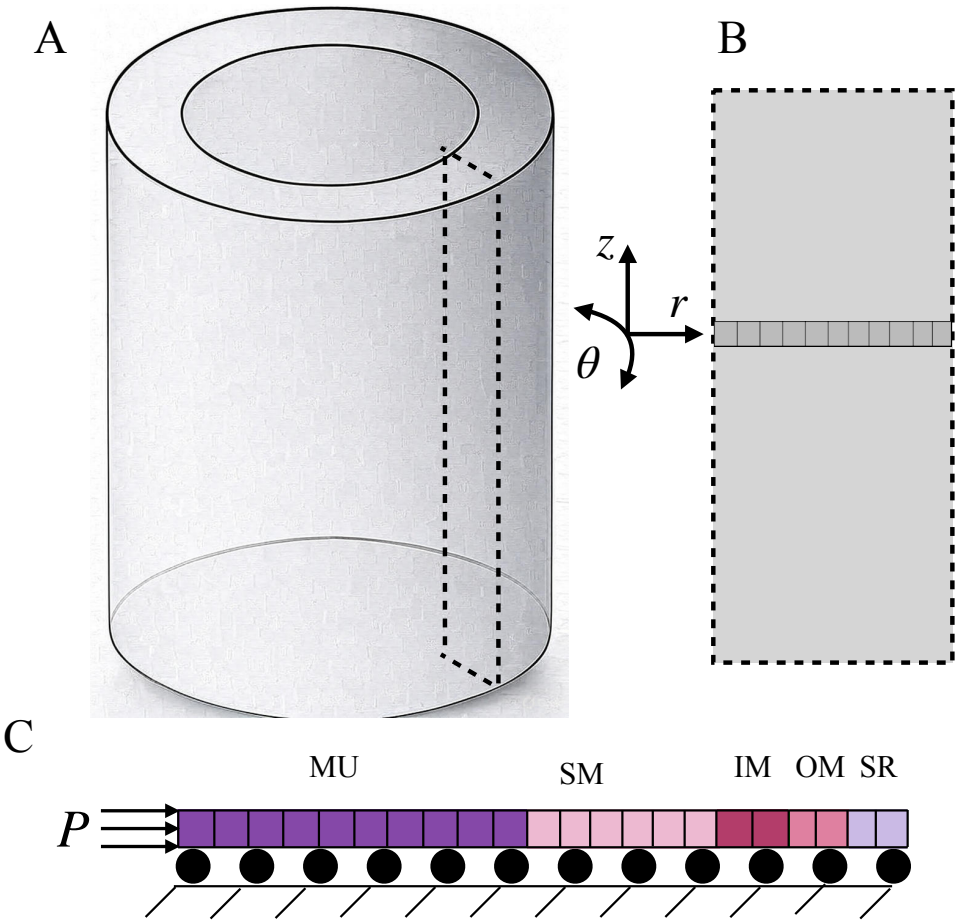
Axisymmetric multilayered finite-element representation of the human appendix. A) Cylindrical tube as a model of human appendix: the dotted line represents the axisymmetric surface of the modeled cylinder. B) Axisymmetric strip with the discretization used along with the entire axisymmetric surface. C) Different layers (mucosa-MU, submucosa-SM, inner muscularis-IM, outer muscularis-OM, and serosa-SR) of the modeled appendix and kinematic and physical boundary conditions.

We use Abaqus/CAE 2024 (Standard) for the simulations (Dassault Systèmes, 2024a), with constitutive models implemented via a user material. The tissue strip is partitioned radially into layers according to layer thicknesses found earlier (Table 2). These partitions are then meshed with four-node axisymmetric CAX4H elements using a global seed size of *h*, such that the strip contains only one element in the longitudinal direction (mesh convergence is shown in Appendix C). Partitioning first ensures that element edges coincide with layer boundaries and that each layer is at least one element thick (Fig. 4C).

## 3. Results and discussion

First, we will explore how layer- and condition-specific mechanical properties and loading, considered separately, affect the tissue stress. Second, we consider the changes in mechanical properties and intraluminal pressure concurrently, to investigate the progression of appendicitis. Finally, we discuss the case of lymphoid hyperplasia, as a separate disease mechanism.

### 3.1. The effect of increasing intraluminal pressure (*P* )

Once the infection begins to affect the mucosal layer, luminal fluid starts to accumulate within the appendix, leading to a progressive increase in intraluminal pressure (*P* ). To understand the effect of increasing pressure, we simulated different intraluminal pressures alongside gangrenous-tissue properties, representing the most advanced pathology (Fig. 5A).

**Figure 5.**
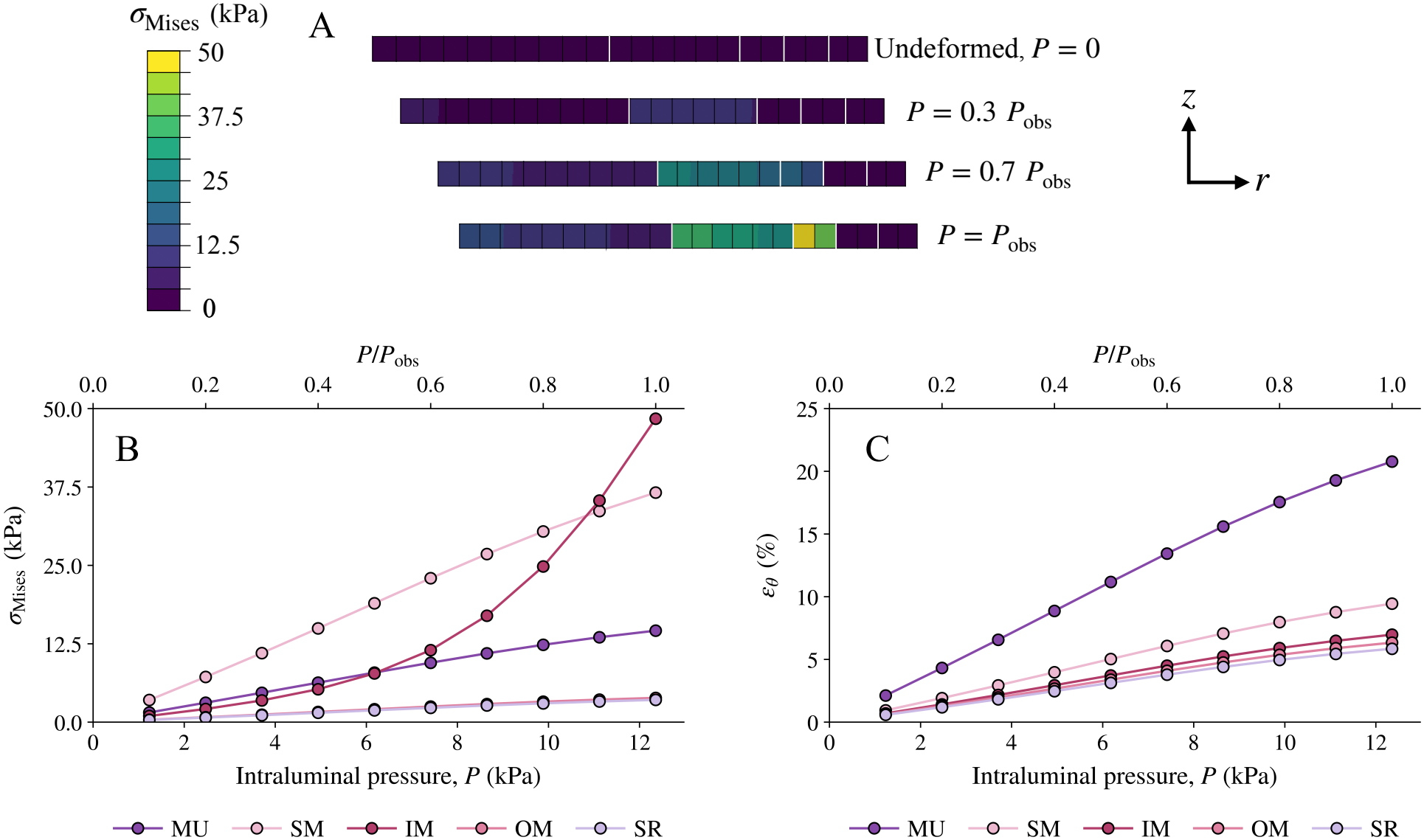
Mechanical response of the appendiceal wall under increasing intraluminal pressure. Deformation and stress distribution in the axisymmetric strip (A) and layer-wise von Mises stress (B) and strain (C), shown at ten different intraluminal pressure levels. (MU: mucosa, SM: submucosa, IM: inner muscularis, OM: outer muscularis, and SR: serosa).

In this work, circumferential strain was computed from the radial displacement of the appendiceal wall. For a material point at initial (undeformed) radius *R* that moves to current radius *r* = *R* + *u*_*r*_, axisymmetry gives the circumferential engineering strain

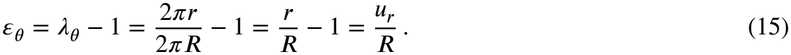

For each layer, *ε*_*θ*_ is evaluated at the node on the layer’s inner boundary, using that node’s radial displacement *u*_*r*_ and its initial radius *R* (calculated from the wall thickness *b*, and relative thickness *b*_*ℓ*_/*b* in Table 2), and is reported as a percentage. Similarly, the von Mises stress reported for each layer is that of the layer’s innermost boundary element, averaged over the element’s integration points.

In every layer, stress and strain rose as intraluminal pressure increased toward *P*_obs_ (Fig. 5). At lower pressures, stress was highest in the submucosa, the stiffest layer. As the pressure reached the maximum value, however, the inner muscularis underwent a steep rise in stress, despite a significantly lower shear modulus (Fig. 5B). The presence of circumferentially aligned fibers leads to this nonlinear behavior, as they contribute little at low strain, but stiffen sharply as circumferential strain increases (Fig. 5B, C). Other layers, with isotropic or more longitudinally aligned fibers, don’t stiffen as much under pressure loading. Essentially, increasing intraluminal pressure tends to concentrate stress in two critically important layers in the middle of appendiceal wall, the submucosa and inner muscularis.

### 3.2. The effect of healthy versus inflamed appendiceal tissue

To isolate the effect of material degradation, we next applied the same intraluminal pressure to healthy, purulent, and gangrenous tissue (Fig. 6). We quantified the change in material properties with a material-degradation index, *η*_C_, defined as

**Figure 6.**
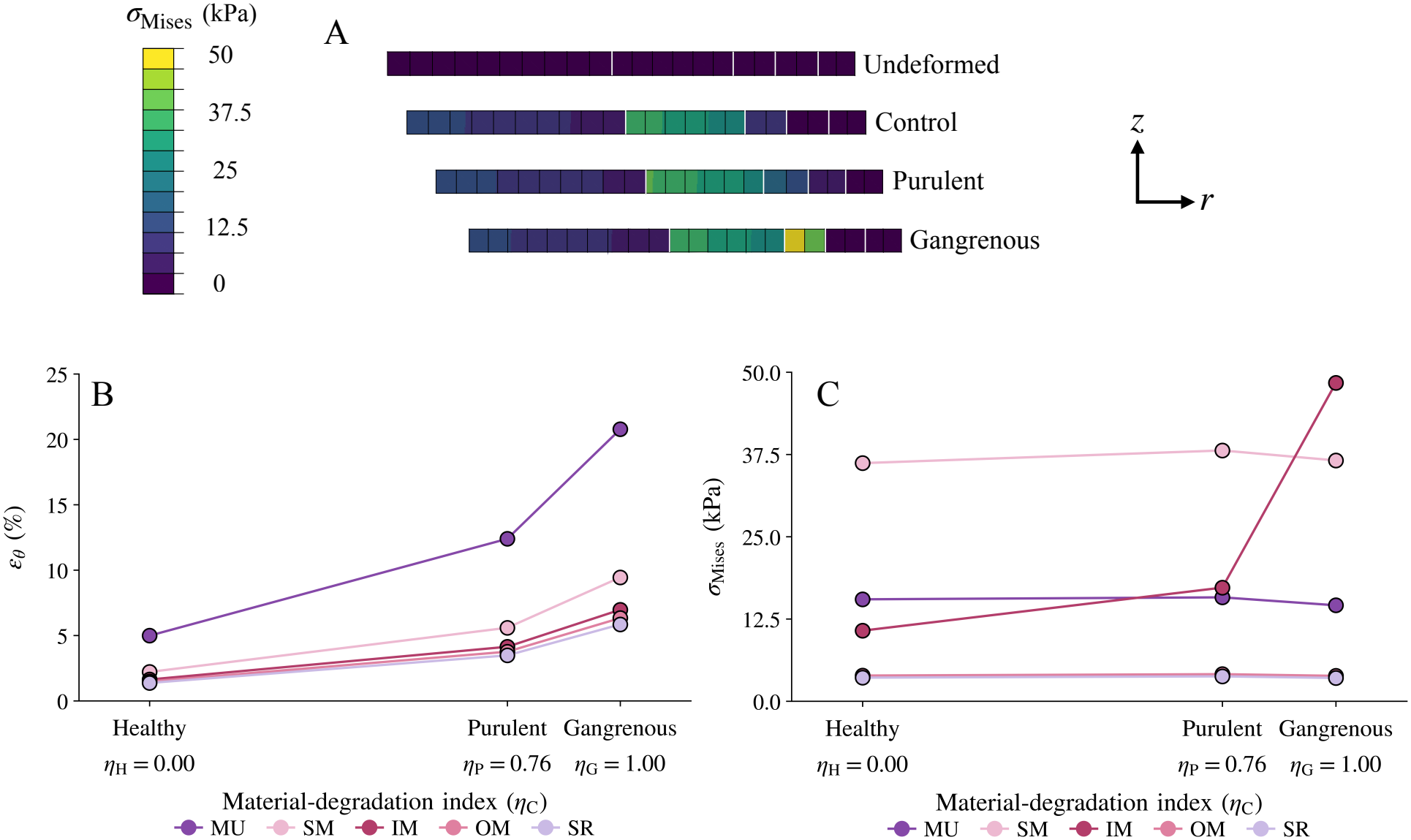
Mechanical response of healthy and inflamed appendiceal tissues under equal intraluminal pressure. A) Stress distribution and deformation (relative to the undeformed configuration) of the axisymmetric strip for healthy, purulent, and gangrenous tissue at the same intraluminal pressure. B) Circumferential strain (*ε*_*θ*_) for each appendiceal wall layer (MU: mucosa, SM: submucosa, IM: inner muscularis, OM: outer muscularis, and SR: serosa) is plotted against the material-degradation index, *η*_C_. C) Von Mises stress (*σ*_Mises_) is similarly plotted against the material-degradation index, *η*_C_.

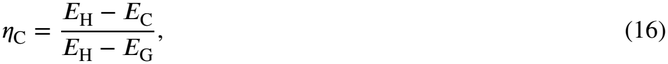

where C ∈ {H, P, G} and *η*_H_ = 0; this places the disease conditions along a spectrum from 0 to 1 such that *η*_P_ = 0.76, *η*_G_ = 1.

The gangrenous and purulent appendix deformed more than the healthy appendix (Fig. 6A), with circumferential strain increasing monotonically in every layer as the material degraded (Fig. 6B). Stress, however, stayed mostly flat as *η*_C_ increased, except for the inner muscularis (Fig. 6C).

The divergence of the inner muscularis from the other layers reflects two competing effects of material degradation: reducing the stiffness for a given deformation will lower stress, but a softer material will deform more, raising stress. In most layers these effects roughly cancel, keeping stress nearly constant as the material degraded. In the inner muscularis, however, the increase in deformation caused a disproportionately large increase in stress due to its circumferentially aligned fibers.

It is important to note that even when stress remains constant, weaker material properties may still leave the tissue more prone to perforation. Previous studies in the thoracic aorta have found a linear correlation between stiffness and ultimate stress (Lee et al., 2024), presumably due to a shared role of collagen in both properties. While strength data in human appendix is not available, studies in mice report a ≈ 21 % reduction in the ultimate tensile strength of inflamed relative to healthy properties (Gong et al., 2017). This suggests that as the tissue is degrading, it loses both stiffness and strength, narrowing the gap between the stress experienced by the tissue and the stress at which it will fail. The inner muscularis likely has the greatest increase in perforation susceptibility, because its stress actually rises while the material degrades.

### 3.3. The role of anisotropic material properties *k*_1_ and *k*_2_

Given the dominant role of the collagen fibers in the submucosa, we examine how the GOH model’s two anisotropic parameters, *k*_1_ (a stress-like parameter) and *k*_2_ (a dimensionless parameter), affect stress throughout the five layers. Here we consider gangrenous properties under peak intraluminal pressure, and sweep each parameter individually in all fiber-reinforced layers while holding the other at its default value (*k*_1*ℓ*_ = 1.0*µ*_*ℓ*_, *k*_2*ℓ*_ = 100.0): *k*_1*ℓ*_/*µ*_*ℓ*_ ∈ {1.0, 2.0, 3.0, 4.0, 5.0} and *k*_2*ℓ*_ ∈ {100, 200, 300, 400, 500} (Fig. 7).

**Figure 7.**
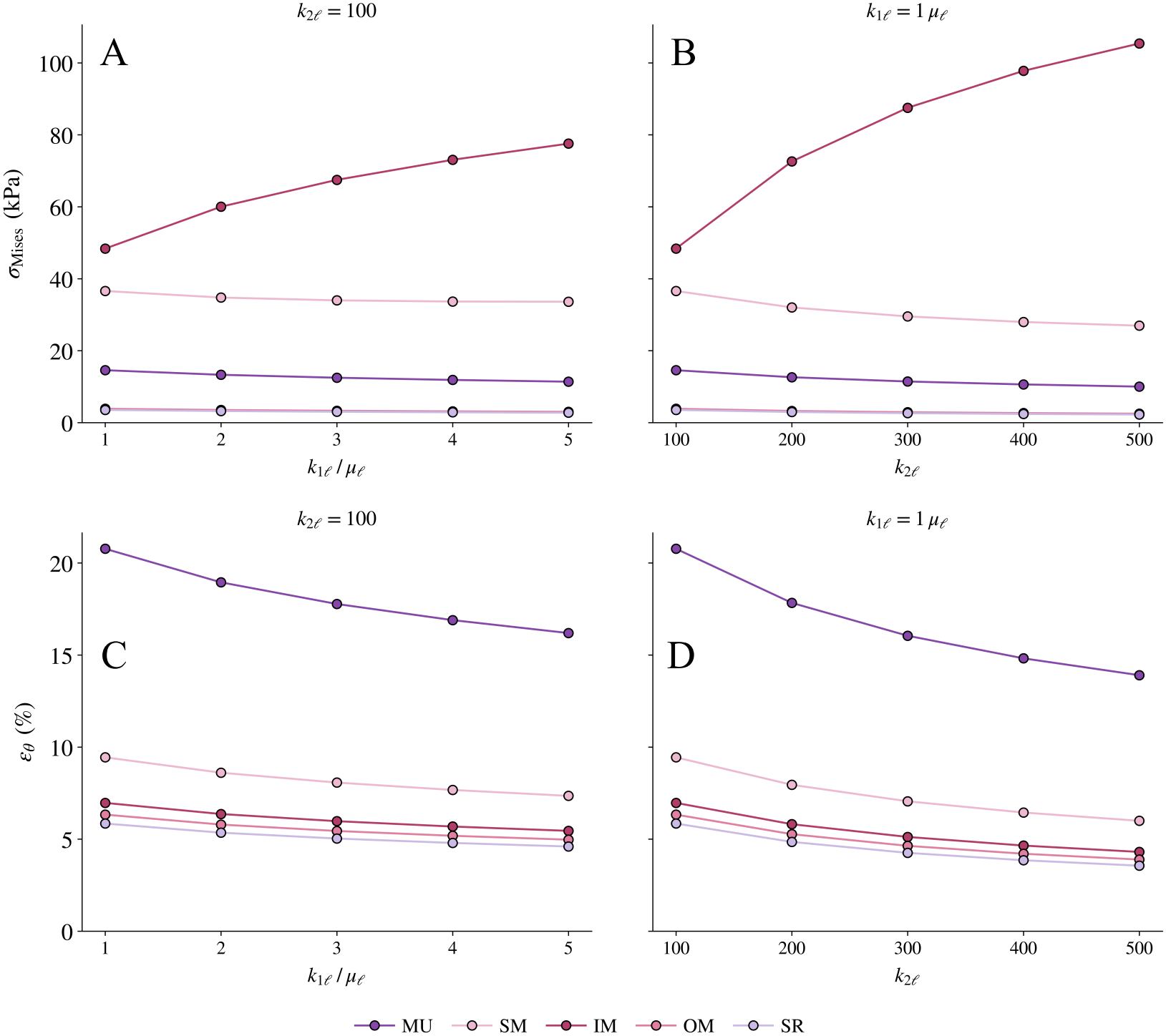
The effect of the anisotropic stress-like parameter (*k*_1*ℓ*_) and dimensionless parameter (*k*_2*ℓ*_) on the layer-wise mechanical response of the appendiceal wall. A, B) von Mises stress (*σ*_Mises_) and C, D) circumferential strain (*ε*_*θ*_) in the mucosa (MU), submucosa (SM), inner muscularis (IM), outer muscularis (OM), and serosa (SR). In (A, C), *k*_1*ℓ*_/*µ*_*ℓ*_ is varied with *k*_2*ℓ*_ = 100; in (B, D), *k*_2*ℓ*_ is varied with *k*_1*ℓ*_ = 1 *µ*_*ℓ*_.

Increasing either parameter, but especially *k*_2*ℓ*_, redistributes the load onto the inner muscularis, whose circumferential fibers end up carrying a disproportionate share of the stress as the fibers stiffen (Fig. 7A, B). An isolated sweep of each anisotropic layer’s parameters, with the other layers modeled nearly isotropically, also confirmed the sensitivity of the inner muscularis (Table D.1, Fig. D.1).

Unlike stress, circumferential strain decreased consistently across every layer, with *k*_2*ℓ*_ producing a larger reduction than *k*_1*ℓ*_ (Fig. 7C, D). This highlights an important issue for clinical risk assessment: outer diameter or circumferential strain are geometric measures that are easy to assess radiologically, but material failure is a stress-driven phenomenon, occurring when the stress experienced by a tissue exceeds its ultimate strength (Vorp, 2007; Vande Geest et al., 2006). Furthermore, tissue-level measurements like outer diameter and circumferential strain can miss local or layer-specific changes. Both of these phenomena can be seen in these results. As the fibers stiffen, circumferential strain decreases while stress increases; furthermore, the stress in some layers increases disproportionately. Despite their convenience, radiological markers are a poor estimate of perforation risk, underscoring the need for a stress-based criterion, rather than a size-based one.

### 3.4. The effect of change of inter-layer mechanical properties

Material properties are susceptible to uncertainty, particularly when estimating layer-specific properties from bulk tissue values. To estimate the effect of this uncertainty, we test a localized redistribution of collagen densities between two adjacent layers while keeping the overall stiffness fixed. Specifically, we introduce a collagen-density factor *s* ∈ [0.8, 1.2] that adjusts *ρ*_SM_ and *ρ*_IM_ in opposite directions about their default values 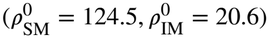:

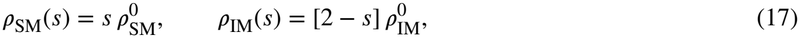

recovering both defaults exactly at *s* = 1 (Table 3).

**Table 3.**
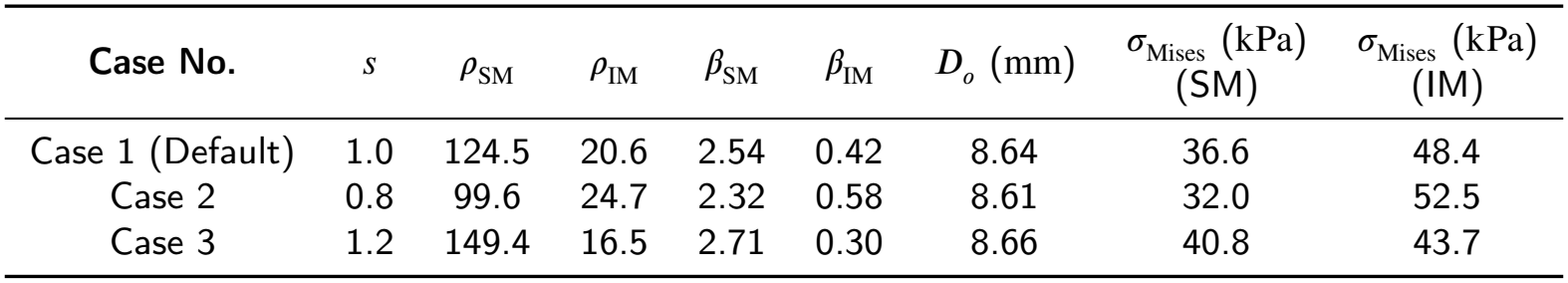
Change of collagen-density factor *s*, and the corresponding collagen density and stiffness ratio of the submucosa and inner muscularis (*ρ*_SM_, *ρ*_IM_, *β*_SM_, *β*_IM_), outer diameter (*D*_*o*_), and von Mises stress (*σ*_Mises_) in the submucosa (SM) and inner muscularis (IM).

| **Case No.** | *s* | *ρ*<sub>SM</sub> | *ρ*<sub>IM</sub> | *β*<sub>SM</sub> | *β*<sub>IM</sub> | *D<sub>o</sub>* (mm) | *σ*<sub>Mises</sub> (kPa)<br>(SM) | *σ*<sub>Mises</sub> (kPa)<br>(IM) |
|---|---|---|---|---|---|---|---|---|
| Case 1 (Default) | 1.0 | 124.5 | 20.6 | 2.54 | 0.42 | 8.64 | 36.6 | 48.4 |
| Case 2 | 0.8 | 99.6 | 24.7 | 2.32 | 0.58 | 8.61 | 32.0 | 52.5 |
| Case 3 | 1.2 | 149.4 | 16.5 | 2.71 | 0.30 | 8.66 | 40.8 | 43.7 |

Redistributing the collagen density barely affects the radiological marker outer diameter (less than 0.5 %, Fig. 8). Yet beneath this nearly unchanged geometric response, the two load-bearing layers move in opposite directions, with the stiffened layer experiencing higher stress. This is true across a range of values (*s* = 0.80 to 1.20, Fig. 8).

**Figure 8.**
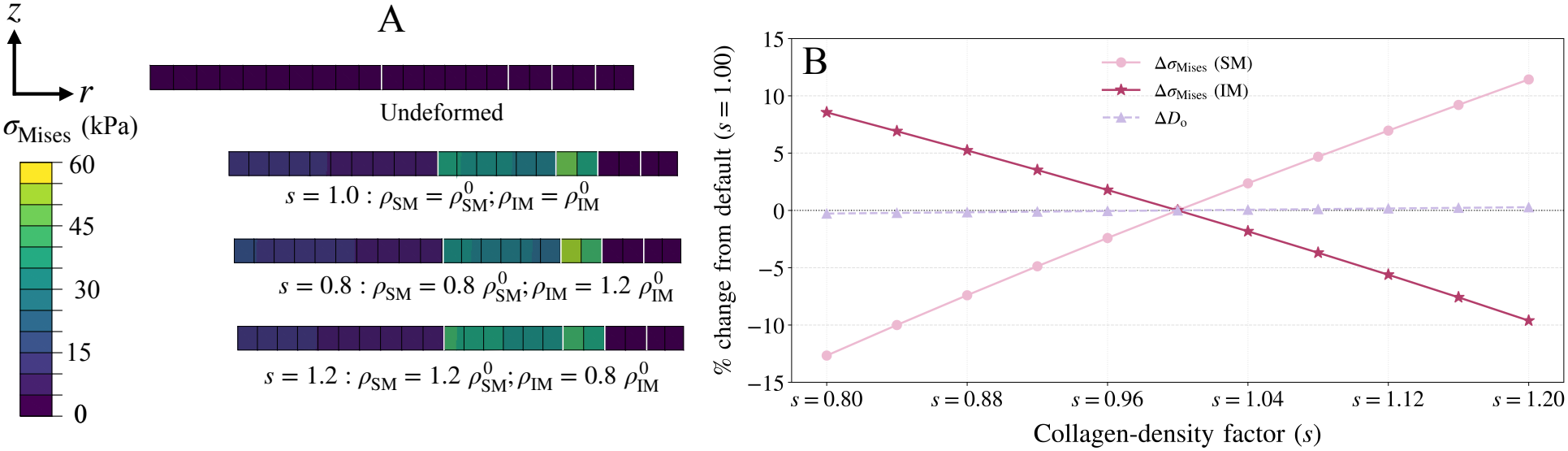
The effect of redistributing collagen density between two primary load-bearing layers, submucosa: SM and inner muscularis: IM (*ρ*_SM_(*s*), *ρ*_IM_(*s*)) on stress and outer diameter. A) Stress distribution in the axisymmetric strip for the three test cases (Table 3). B) Plots of percentage outer diameter and layer stress change against collagen-density factor (*s*).

Here again, we see how radiological markers can misunderstand perforation risk because they are blind to the localized stress redistribution governing failure. Whole-wall radiological markers cannot identify perforation risk the same way as localized, layer-specific stress measurements.

### 3.5. Acute appendicitis results in changes in material properties alongside increasing pressure

In this section, we investigate how stress and deformation evolve during the progression of infection-driven acute appendicitis, during which both the tissue properties and intraluminal pressure are evolving concurrently. Infection in the appendix typically begins in the inner mucosal layer and progressively spreads outward through the entire appendiceal wall over time (Fig. 9A) (Carr, 2000). Here, we adopt a timeline of 55.5 h (Elniel et al., 2018) for acute appendicitis progression from symptom initiation to gangrenous condition. Early inflammation has been reported to reach the mucosa and submucosa within the first 24 h, spreading to the inner and outer muscularis over the next 24 h, and reaching the serosa by 48 h to 55.5 h, marking full-thickness (gangrenous) involvement (Kaminskas et al., 2021; Lotfollahzadeh et al., 2024) (Fig. 9B). Here, for simplicity, we divided the first 24 hours equally between the mucosa and submucosa (12 hours each), while the subsequent 24 hours were equally allocated to the inner and outer muscularis layers (12 hours each). During this time, pressure increases linearly from 0 to *P*_obs_ at 55.5 h.

**Figure 9.**
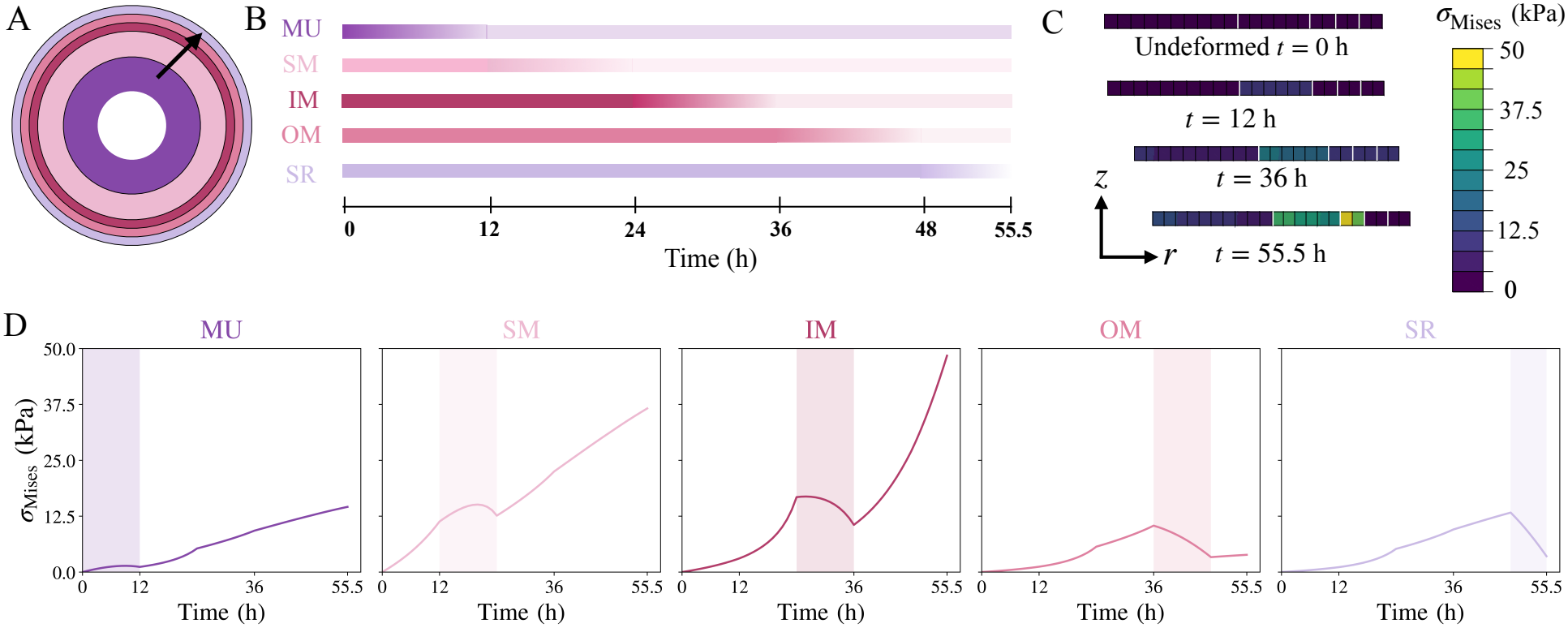
Infection progression and the resulting stress evolution across appendiceal wall layers (MU: mucosa, SM: submucosa, IM: inner muscularis, OM: outer muscularis, and SR: serosa). A) Progression of acute appendicitis, and B) infection-spread timeline. C) Spatial distributions of von Mises stress across layers at selected time points. D) Temporal evolution of the von Mises stress in acute appendicitis. Shading represents the infection timeline of the corresponding layers.

The simulations were initialized with healthy appendix material properties and evolved toward gangrenous values (Table 2) according to

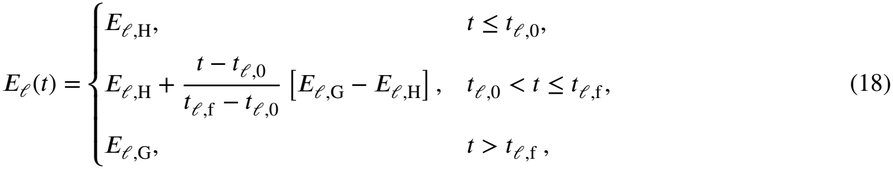

where *t*_*ℓ*,0_ and *t*_*ℓ*,f_ are respectively the starting and ending time of infection in a specific layer (Fig. 9B).

As infection progresses, we see increasing deformation of the appendiceal wall and stress in every layer (Fig. 9C). The interaction between intraluminal pressure, which rises continuously throughout, and the tissue properties, which decrease only once infection reaches a layer, resulted in a brief plateau of the layer stresses (Fig. 9D). Again, this is because pressure tends to increase stress while softening can potentially reduce it.

### 3.6. Lymphoid hyperplasia results in increased stress without intraluminal pressure

Lymphoid hyperplasia is a distinct pathology that arises from the enlargement of lymphoid follicles, not infection of the appendix itself (Otto and Nagalli, 2023); in these cases, growth of mucosal lymphoid follicles narrows the lumen, producing appendicitis-like symptoms, especially in younger patients (Hemingway, 2025) . Here, we investigate lymphoid hyperplasia to understand the symptomatic overlap (Fig. 10A).

**Figure 10.**
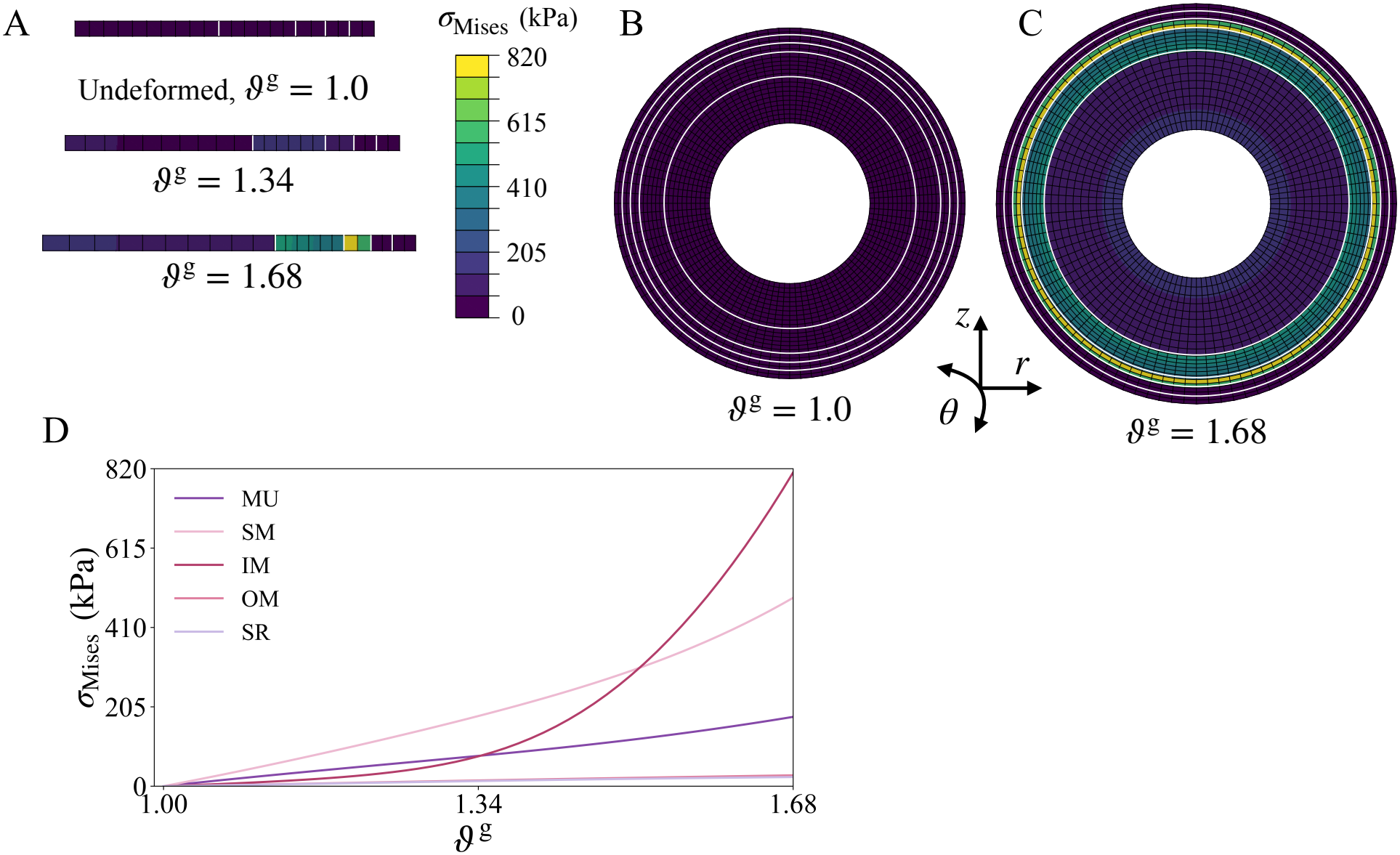
Lymphoid hyperplasia-induced growth and its mechanical consequences in the appendiceal wall. A) Lymphoid follicle growth in lymphoid hyperplasia. B) Axisymmetric strip configurations showing increasing mucosal growth, characterized by growth parameter *ϑ*^g^ = 1.0, 1.34, 1.68. C) Cross-sectional representation of the lymphoid hyperplasia at growth value *ϑ*^g^ = 1.68. D) Evolution of local von Mises stress (*σ*_Mises_) in corresponding tissue layers with mucosal growth parameter (*ϑ*^g^).

Because lymphoid hyperplasia does not originate from appendiceal infection (Ucar Karabulut et al., 2022; Kaya, 2020), we retained healthy properties throughout. The lymphoid-rich mucosa has been shown to thicken by 1.48 to 1.60 times (Park, 2011); in simulations, this was found to correlate to *ϑ*^g^ = 1.68. Following the growth modeling described earlier in Sec. 2.1.2, the volume growth increases linearly throughout the simulation.

As mucosal lymphoid follicles expand, luminal space progressively narrows (Fig. 10B, C), as outward growth is constrained by the surrounding submucosa and inner muscularis. Stress primarily increases in these two layers, the submucosa first because it is the stiffest layer, and, later, the inner muscularis as its circumferentially aligned fibers began to be stretched significantly (Fig. 10D).

Interestingly, the evolution of stress in the layers is quite similar to the simulations of increasing intraluminal pressure (Fig. 5), despite a different mechanism (pressure versus growth). Both cases produce the same submucosa–inner muscularis stress concentration, with the inner muscularis eventually overtaking the submucosa. This suggests that lymphoid hyperplasia can independently drive the wall toward the same mechanically vulnerable state.

## 4. Conclusion

Our study establishes a framework that offers a qualitative, mechanics-based perspective on acute appendicitis progression that is consistent with the emerging view of appendicitis as a dynamically evolving process involving coupled inflammation, pressure build-up, and tissue growth, rather than a purely obstruction-driven phenomenon.

Our results suggest that perforation is governed less by global deformation and more by localized stress amplification, with the location of peak stress set by the interplay between pressure build-up and layer-specific fiber response. This points to the need for accurate layer-wise mechanical characterization, which current data do not yet provide. Comparing healthy and inflamed tissue further suggests that material degradation, not pressure alone, is an important driver of perforation risk. These results indicate that diameter alone is an incomplete indicator of perforation risk in this framework. While mechanical stress cannot be directly measured using routine clinical imaging, mechanomedicine is an emerging field, and further advances in clinical technology could make mechanics-based markers feasible as an informative basis for clinical decision-making.

This study presents the first multilayered computational biomechanical model of the human appendix and its associated diseases. As an initial modeling framework, the present study has some limitations related to the estimation of material properties, geometry, and timeline of disease progression. The mechanical properties of appendiceal tissue are estimated indirectly via a scaling relationship with colonic tissue and microscale indentation data, in the absence of macroscale appendiceal experimental data. This assumption most directly affects the magnitude, not necessarily the qualitative pattern of the results. The relative distribution of mechanical properties among the appendiceal wall layers is assumed to remain unchanged between healthy and diseased cases. This assumption is reasonable for the present analysis; however, layer-specific characterization would be valuable for future studies. In addition, because collagen fibers in the mucosa and serosa are randomly dispersed, we model these layers with an isotropic matrix alone. These fibers, however, still contribute a nonlinear, strain-stiffening response, so a purely isotropic matrix may slightly underestimate the response of these layers at large deformations. The model assumes axisymmetric geometry and uniform pressure loading, which cannot fully capture spatiotemporal heterogeneity. The layer-by-layer infection-spread timeline is a simplifying assumption adopted in the absence of direct histologically resolved experimental data. To address these gaps, direct mechanical characterization of appendiceal tissue, patient-specific non-axisymmetric geometries with heterogeneous loading, and layer-resolved timelines of infection-spread data will be necessary. Only then can the specific numerical predictions of this framework be used for patient-risk assessment. The present results should instead be read as a qualitative guide to which mechanical variables matter most, not quantitative predictions.

## CRediT authorship contribution statement

**Redowan A. Niloy:** Conceptualization, Methodology, Software, Formal analysis, Investigation, Data curation, Validation, Visualization, Writing – original draft, Writing – review & editing. **Maria A. Holland:** Conceptualization, Methodology, Resources, Writing – review & editing, Supervision, Project administration, Funding acquisition.

## Declaration of generative AI and AI-assisted technologies in the manuscript preparation process

During the preparation of this work the authors used Claude (Anthropic) and ChatGPT (OpenAI) in order to rephrase and reword portions of the text, check the consistency between the simulation code and the manuscript, and prepare the documentation of the accompanying GitHub repository. After using these tools, the authors reviewed and edited the content as needed and take full responsibility for the content of the published article.

## Data and code availability

The code developed for the present study is available on GitHub at https://github.com/theCoMMaNDlab/Acute_Appendicitis. All other data are included in the article and its appendices.

## Acknowledgments

This work is supported by the National Institutes of Health (NIH) under a Maximizing Investigators’ Research Award, grant number R35GM147029. M.A.H. acknowledges the financial support provided for this research by NIH. The content is solely the responsibility of the authors and does not necessarily represent the official views of the NIH.

## Supplementary information

### A. Stress and elasticity tensor calculation

#### Stress calculation (volumetric part)

The volumetric part of the second Piola–Kirchhoff stress is derived from the volumetric free energy function as

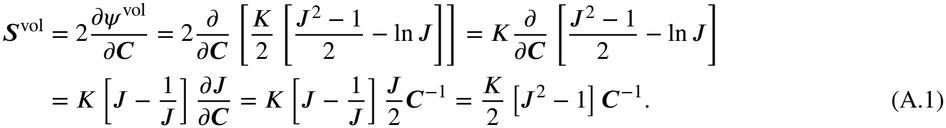

The second Piola–Kirchhoff stress is then pushed forward into the spatial configuration to obtain the Cauchy stress,

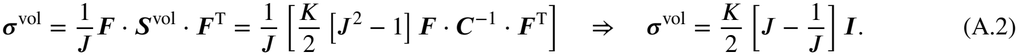

#### Lagrangian elasticity tensor calculation (volumetric part)

The volumetric Lagrangian elasticity tensor (**C**^vol^) is defined as

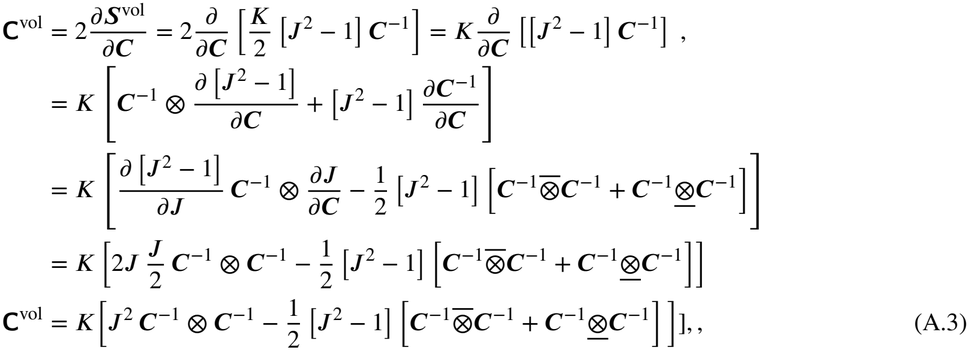

where we used 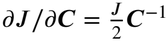 and the derivative of the inverse of a symmetric second-order tensor ***X***,

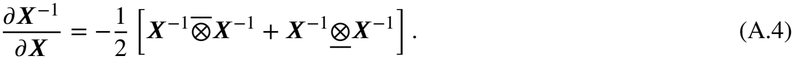

Here, ⊗, 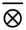, and 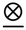 denote the standard, upper, and lower dyadic products of two second-order tensors (Holland, 2018).

The Lagrangian elasticity tensor is then pushed forward to get the Eulerian or spatial elasticity tensor,

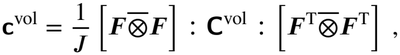

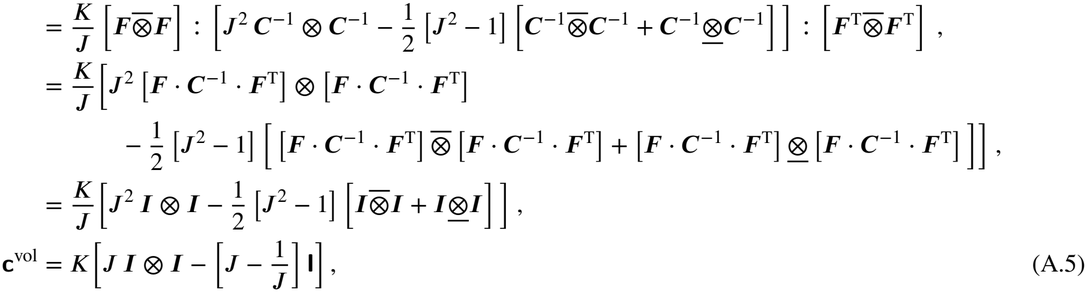

where we used ***F*** · ***C***^−1^ · ***F*** ^T^ = ***F*** · ***F*** ^−1^ · ***F*** ^−T^ · ***F*** ^T^ = ***I*** and 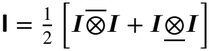 is the fourth-order symmetric identity tensor (Holland, 2018).

#### Stress and elasticity tensor expression for lymphoid hyperplasia

For the growth-associated simulation in the case of lymphoid hyperplasia, the final form of Cauchy stress is

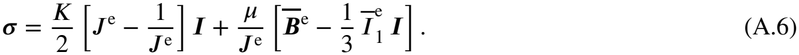

The elastic part of the Eulerian elasticity tensor is

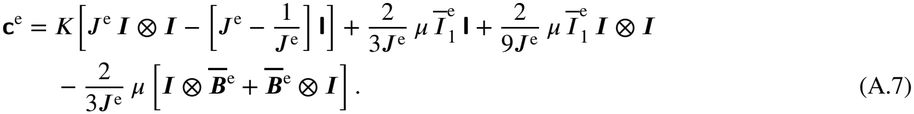

#### Note

For the Abaqus implementation, a geometric tangent term is added to the Eulerian elasticity tensor (Holland, 2018); this term is included in our user material subroutine (UMAT).

### B. Data for analyzing the individual layer thickness proportion

We used three histological sections in our layer thickness ratio analysis.

**Table B.1.** Layer-wise appendix wall thickness ratio measurements obtained from histological analysis of three samples. Standard deviations for each layer are calculated over all 36 lines between the three samples.

| **Sample** | **Mucosa** | **Submucosa** | **Inner muscularis** | **Outer muscularis** | **Serosa** |
|---|---|---|---|---|---|
| Sample 1 | 0.65 ± 0.07 | 0.15 ± 0.05 | 0.06 ± 0.01 | 0.06 ± 0.01 | 0.07 ± 0.02 |
| Sample 2 | 0.29 ± 0.05 | 0.40 ± 0.06 | 0.12 ± 0.05 | 0.12 ± 0.04 | 0.09 ± 0.04 |
| Sample 3 | 0.52 ± 0.07 | 0.22 ± 0.09 | 0.09 ± 0.01 | 0.09 ± 0.01 | 0.08 ± 0.02 |
| Mean ± SD | 0.48 ± 0.16 | 0.26 ± 0.12 | 0.09 ± 0.03 | 0.09 ± 0.03 | 0.08 ± 0.03 |

### C. Mesh sensitivity analysis

To ensure that this resolution is sufficient to capture layer stresses, we performed a mesh sensitivity analysis. We consider five progressively refined meshes, with seed size *h* = *b*/10, *b*/20, *b*/40, *b*/80, and *b*/160; the resulting meshes thus range from 11 to 176 elements. As an extreme case, we consider gangrenous-tissue properties subjected to maximum intraluminal pressure, and focus on the maximum principal stress at the inner muscularis layer, the most sensitive layer under the loading condition. Since refinement subdivides that location into multiple through-thickness elements, and stress varies significantly across the thickness, we average the principal stress over the corresponding 2, 4, 8, or 16 elements to obtain a single representative value at the same physical location (Fig. C.1A). The stress changes < 0.1% from *h* = *b*/20 to *h* = *b*/40, so we adopt *h* = *b*/20 for the remaining simulations (Fig. C.1B).

**Figure C.1.**
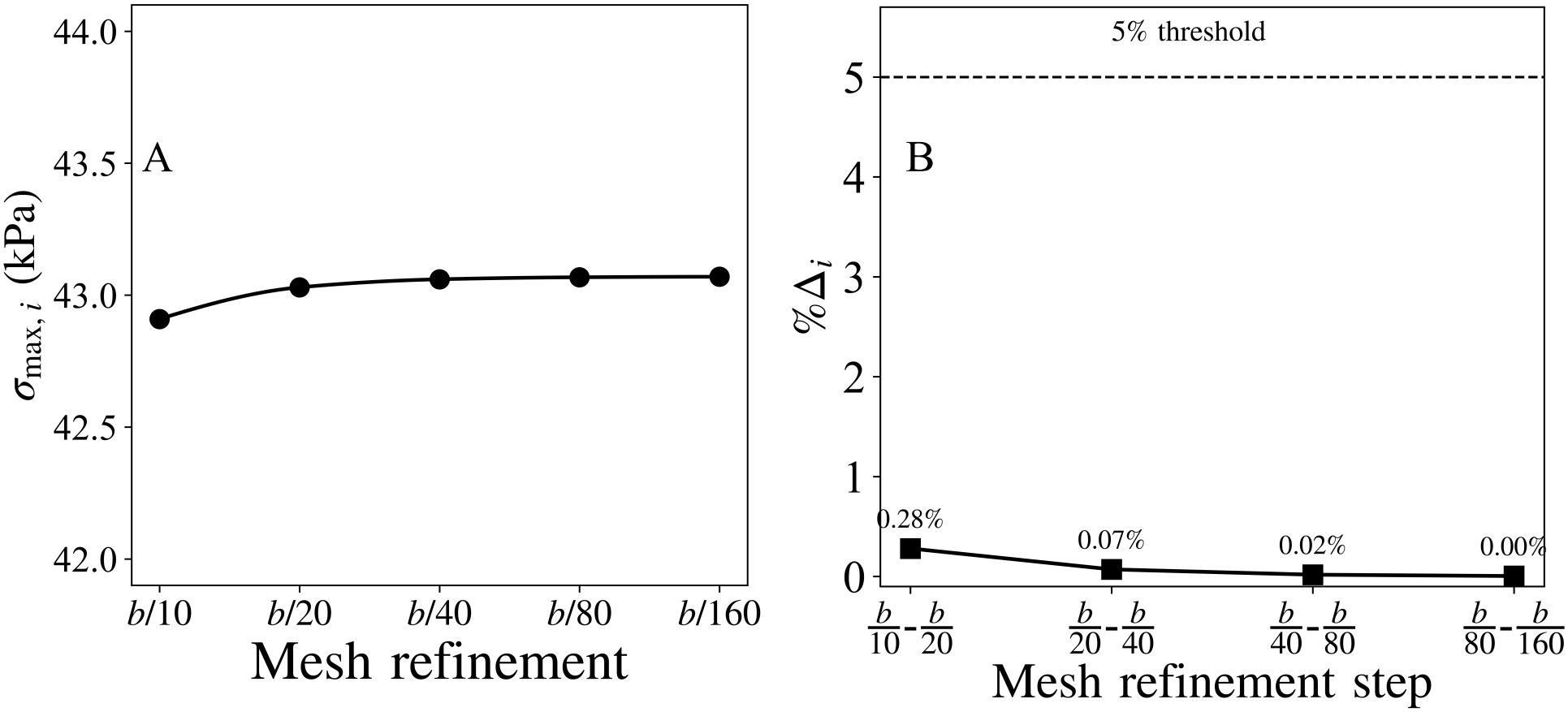
Mesh sensitivity (convergence) analysis using maximum principal stress in the inner muscularis layer. A) Maximum principal stress as a function of mesh refinement, from the coarsest mesh (*h* = *b*/10) to the finest (*h* = *b*/160), where each successive mesh halves the characteristic element edge length relative to the previous one. B) Percent change in stress relative to the previous, coarser mesh at each refinement step.

### D. Parametric sweep analysis of *k*_1_ and *k*_2_ for each anisotropic tissue layer

To understand the sensitivity of the anisotropic tissue layers, we swept (*k*_1*ℓ*_, *k*_2*ℓ*_) separately for each of the three fiber-oriented layers, holding the other two layers at a constant value (Table D.1, Fig. D.1). This confirmed that only the inner muscularis’s stress and displacement responded meaningfully to its own *k*_1_, *k*_2_, while the submucosa and outer muscularis stayed essentially uniform, reinforcing that fiber orientation, not baseline stiffness, governs whether *k*_1_, *k*_2_ matter (Fig. D.1).

**Table D.1.** Nearly isotropic anisotropic-parameter values assigned to the two non-swept layers during the parametric sweep of each tissue layer.

| **Parametric pair varied** | **Fixed *k*<sub>1</sub> parameters** | **Fixed *k*<sub>2</sub> parameters** |
|---|---|---|
| (*k*<sub>1SM</sub>, *k*<sub>2SM</sub>) | *k*<sub>1IM</sub> = 0.01*μ*<sub>IM</sub>, *k*<sub>1OM</sub> = 0.01*μ*<sub>OM</sub> | *k*<sub>2IM</sub> = *k*<sub>2OM</sub> = 1.0 |
| (*k*<sub>1IM</sub>, *k*<sub>2IM</sub>) | *k*<sub>1SM</sub> = 0.01*μ*<sub>SM</sub>, *k*<sub>1OM</sub> = 0.01*μ*<sub>OM</sub> | *k*<sub>2SM</sub> = *k*<sub>2OM</sub> = 1.0 |
| (*k*<sub>1OM</sub>, *k*<sub>2OM</sub>) | *k*<sub>1SM</sub> = 0.01*μ*<sub>SM</sub>, *k*<sub>1IM</sub> = 0.01*μ*<sub>IM</sub> | *k*<sub>2SM</sub> = *k*<sub>2IM</sub> = 1.0 |

**Figure D.1.**
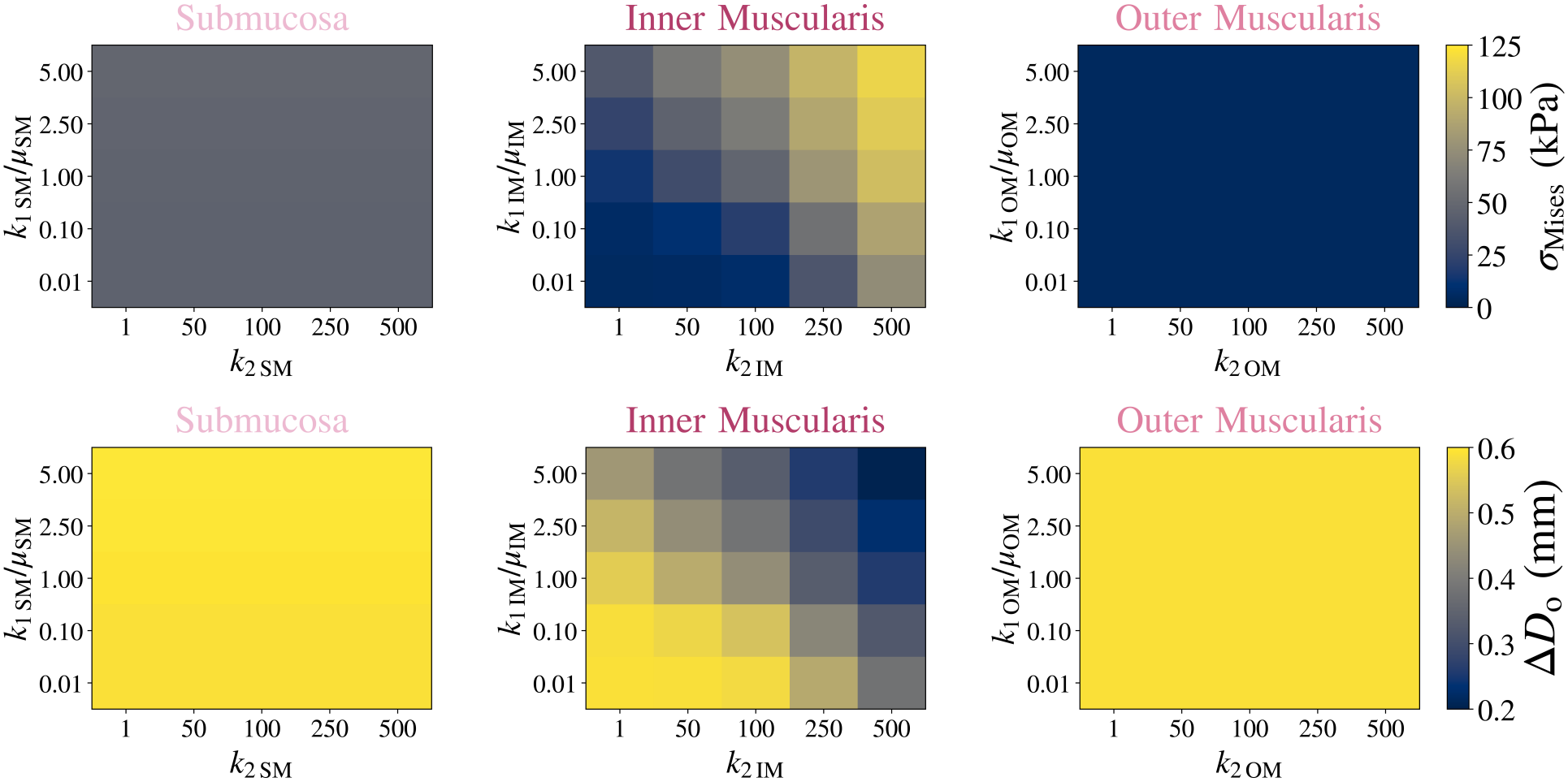
Two-way parametric sweep analysis of anisotropic parameters *k*_1_ and *k*_2_ among the submucosa, inner muscularis, and outer muscularis layers. Stress is calculated in the corresponding layer (top row), while the change in outer diameter is used as a proxy for overall deformation (bottom row).

